# Divergent Abdominal Subcutaneous Adipose Tissue Inflammatory Signatures Across Knee Osteoarthritis Pain States: The Study of Muscle, Mobility and Aging (SOMMA)

**DOI:** 10.64898/2026.12.14.773999

**Authors:** Jessica G. Wagner, Tyler A. Mansfield, Cheehoon Ahn, Katie L. Whytock, Peggy M. Cawthon, Daniel S. Evans, Lauren M. Sparks, Kelsey H. Collins, Nancy E. Lane

**Author notes:** Corresponding authors: Jessica G. Wagner & Nancy E. Lane.

## Abstract

**Objectives:** Knee osteoarthritis (KOA) is a leading cause of pain and disability, yet underlying pain mechanisms remain elusive. This study investigated abdominal subcutaneous adipose tissue (ASAT) gene expression, biological pathways, and cellular composition in older adults with KOA across pain states.

**Methods:** One hundred seventeen participants from the SOMMA study with ASAT bulk RNA sequencing and knee radiographs were sorted into 3 groups: KOA Pain (KL≥2, knee pain, n=31), KOA No Pain (KL≥2, no knee pain, n=38), and No KOA No Pain (KL≤1, n=48). ASAT differential gene expression, cell-type proportions, and Hallmark pathway enrichment were assessed using DESeq2, cellular deconvolution, and gene set enrichment analysis, respectively. Models were adjusted for covariates. Secondary analyses evaluated interactions between sex and KOA groups.

**Results:** Compared to No KOA No Pain, 20 differentially expressed genes (DEGs; FDR<0.05) were identified in ASAT from the KOA Pain group, whereas none were detected in KOA No Pain. Inflammatory response, complement system, and KRAS signaling pathways were positively enriched in the KOA Pain group, but negatively enriched in KOA No Pain. Sex modulated the ASAT inflammatory signature in the KOA Pain group, with opposing inflammatory pathway enrichment in women versus men (p_int_<0.0001). Mast cell proportion was elevated in the KOA Pain group versus No KOA No Pain (p=0.03).

**Conclusions:** ASAT from participants with KOA exhibited divergent inflammatory signatures by pain status with activation in painful KOA and suppression in painless KOA, and sex further modified this response. ASAT may regulate systemic immune activation underlying pain phenotypes in KOA.

**Graphical abstract:** 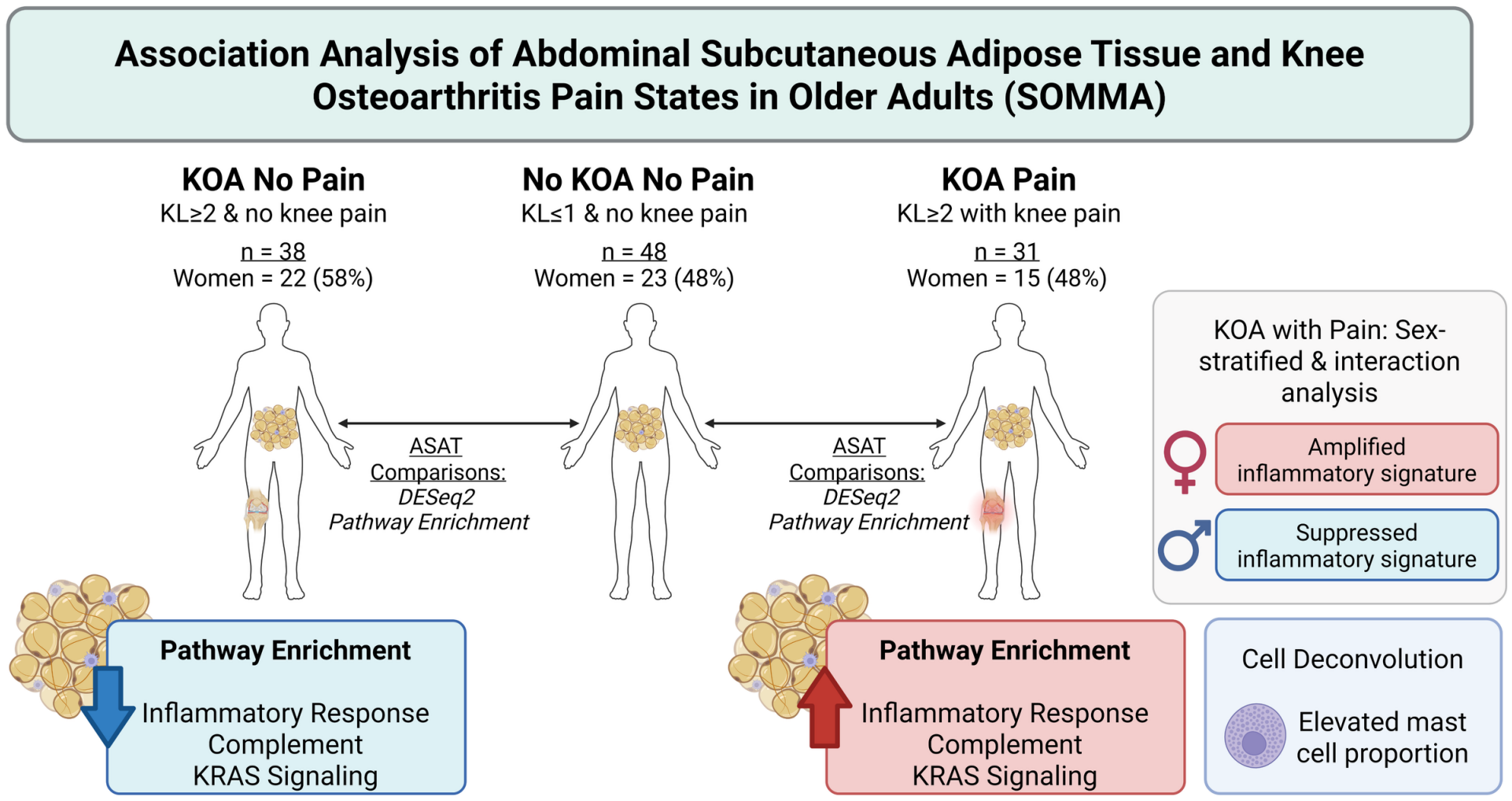

## INTRODUCTION

Knee osteoarthritis (KOA) is a leading cause of pain and disability, affecting nearly 50% of adults over age 70[1]. Sources of pain in KOA are multifactorial[2] and include synovitis and bone growth at knee joint margins, which activate nociceptors and stimulate pain[3]. Adipose tissue has emerged as an active inflammatory organ composed of adipocytes and immune cells, including T cells, macrophages, neutrophils, that may contribute to pain[4]. Adipose-derived cytokines and adipokines can promote inflammation and directly stimulate peripheral nerves[5, 6]. Circulating leptin, an adipokine and satiety hormone, is significantly associated with radiographic KOA and joint pain severity[7, 8]. Complement factors, including adipose-derived complement factor D, have also been implicated in KOA structural changes and pain[9]. However, pain in KOA is often not simply explained by the structural damage. The mechanisms by which adipose tissue and its secreted factors interact with distal knee joint tissues and peripheral nervous system in KOA remains unclear.

Recent epidemiologic studies of individuals either at risk for or with prevalent painful KOA have found that both total and visceral adipose tissue, but not subcutaneous adipose tissue, measured by total body dual energy X-ray absorptiometry was significantly associated with knee pain and widespread pain[10]. Regional adipose tissue depots including the infrapatellar fat pad (IFP) have emerged as key inflammatory tissues to consider in individuals with KOA and pain[11, 12]. The IFP secretes key pro-inflammatory mediators which are elevated in serum and knee joint tissues in KOA[13, 14]. Interestingly, the IFP shares compositional and functional features with abdominal subcutaneous adipose tissue (ASAT), including white adipocytes, immune cell infiltrates, a shared inflammatory secretome[11], and obesity-associated adipocyte hypertrophy[12]. Most studies that seek to define the molecular underpinnings of KOA focus on joint tissues. Therefore, the mechanism by which ASAT contributes to KOA remains unknown.

In older adults, ASAT inflammation was recently identified as a key signature of aging-related physical and cognitive limitations, with ASAT-secreted proteins also been linked to skeletal muscle dysfunction[15]. However, ASAT composition has not been linked with KOA across pain states. Using ASAT biopsies from a subset of participants from the Study of Muscle, Mobility and Aging (SOMMA), we evaluated differences in gene expression, biological pathway enrichment, and cellular composition across participants with symptomatic and asymptomatic KOA.

## METHODS

### Study design

Older adults aged ≥70 years were recruited to SOMMA, which aims to determine the biological processes that contribute to changes in mobility with aging and age-related distease[16]. There are two clinical sites (University of Pittsburgh and Wake Forest University School of Medicine), a biorepository (AdventHealth Translational Research Institute), and a coordinating center (San Francisco Coordinating Center, Sutter Health Research Institute). To be eligible, participants had to be able to complete a 400 m walk at ≥0.6 m/s, be free of life-threatening disease and had no contraindications to magnetic resonance imaging (MRI) or tissue collection. Baseline recruitment occurred between April 2019 to December 2021. Study exclusion criteria include BMI ≥40 kg/m^2^, or if participants reported an inability to walk one-fourth of a mile or climb a flight of stairs, an active malignancy, or advanced chronic disease[16].

Ancillary studies to SOMMA obtained ASAT biopsies from a subset of participants (n=241) at baseline visit[17], and standing knee radiographs at first annual follow-up visit (June 2020 to January 2023). Participants provided written informed consent, and the study was approved by the Western Institutional Review Board-Copernicus Group (no. 20180764) for all participating sites. Data from the November 2025 SOMMA release was analyzed.

### Radiographic and symptomatic KOA

Bilateral, fixed-flexion, weight-bearing posteroanterior knee radiographs of the tibiofemoral and the patellofemoral joints were obtained at the SOMMA first annual follow-up visit using previously published methods[18]. KOA presence and severity was determined with Kellgren-Lawrence grades (KL) on a scale of 0-4[19–21]. Two experienced readers scored a subset of the radiographs, with good interrater reliability (weighted kappa 0.75, 95% confidence interval [CI] 0.69–0.79]. Inter-reader reliability for the presence or absence of radiographic KOA was also good (simple kappa 0.72, 95% CI 0.65–0.79)[18].

For participant-level classification, the maximum KL across the left and right patellofemoral and tibiofemoral joints was used to characterize radiographic KOA severity; knees with a replacement were excluded. Participants were initially classified as having no or minimal radiographic KOA (KL ≤1) or radiographic KOA (KL ≥2). Knee pain was assessed at the first annual follow-up visit by multiple-choice questionnaire and defined as self-reported pain occurring at least monthly and with at least mild intensity when walking on stairs or a flat surface in the knee with the greatest KL grade[22, 23]. When both knees had the same KL grade, participants were classified as having pain if either knee was painful. Participants were then categorized into three analytic groups: “KOA Pain” (those with KL ≥2 with knee pain); “KOA No Pain” (those with KL ≥2 and no knee pain); No KOA No Pain (those with KL ≤1 and no knee pain). Seventeen participants had KL ≤1 with knee pain and were excluded due to limited power and to maintain the focus of the study on pain states within KOA disease.

### General study measurements

SOMMA baseline assessments included self-reported information on birth date, sex, race, and ethnicity[16]. Gait speed was assessed by 400-meter walk. Daily step count was measured using an accelerometer (ActiGraph GT9X) with data processed using the GGIR R package (version 3.1.1)[24]. A set of four standard stairs of steps (10-inch depth and 6-inch height) was used for the timed, repeated 3-lap, 4-step stair climb test. Height was measured on stadiometers, and weight was measured using a digital scale. Body mass index (BMI) was calculated as weight in kilograms divided by height in meters squared (kg/m²). Waist circumference was measured at the narrowest part of the torso between the top of the iliac crest and the xiphoid process using a standard fiberglass tape. Subcutaneous and visceral abdominal adipose tissue volumes were quantified from whole-body MRI as the abdominal adipose tissue volume (subcutaneous and visceral, respectively) within the abdominal compartment using automated segmentation algorithms from AMRA Researcher® (AMRA Medical AB, Linköping Sweden). Respective adipose tissue volumes were then converted to mass in kg using the assumption that the average adipose tissue density was 0.9g/mL. Multimorbidity was classified using the SOMMA multimorbidity scale (0–11), a modification to the Rochester Epidemiology Project multimorbidity scale that includes cancer (excluding non-melanoma skin cancer), chronic kidney disease or renal failure, atrial fibrillation, lung disease (ie, chronic obstructive pulmonary disease, bronchitis, asthma, or emphysema), coronary heart disease (ie, blocked artery or myocardial infarction), depressive symptoms, heart failure, dementia, diabetes, stroke, and aortic stenosis[25].

### ASAT biopsy collection, RNA isolation, and sequencing

A detailed description of biopsy sample collection and processing is available here[17]. Briefly, ASAT biopsies were performed via tumescent liposuction (with a maximum of three needle passes) between the flank and the abdominal midline, below the umbilical scar. ASAT samples were flash-frozen in liquid nitrogen for subsequent bulk RNA sequencing. Frozen ASAT samples were homogenized using pellet pestle cordless motor. RNA was subsequently extracted using the RNeasy Lipid Tissue Mini Kit (Qiagen #74804). Nanodrop Spectrophotometer was used to measure RNA concentration and ratio. Library preparation was conducted using Mini Amp Plus Thermal Cycle (Thermo Fisher) and magnetic racks (Zymo Research) with a total of 500 ng of RNA. Library concentration was measured using Qubit dsDNA HS Assay Kit (Invitrogen Q32851) and the Qubit 4 Fluorometer device (Invitrogen). Individual libraries were pooled and sequenced using a NovaSeq 6000 (Novagene) following in-house established protocols which also run quality control checking. Raw RNAseq reads were inspected for quality using FastQC v0.11.9 (Barbraham Institute, Barbraham, England). Reads were then aligned to the human reference transcriptome (Homosapiens.GRCh38.cdna v94) using kallisto[26]. Transcript-level estimated counts were summarized to the gene level using tximport (version 1.38.2, R) with transcript-to-gene mappings from EnsDb v94. Gene-level counts and average transcript-length offsets were imported into DESeq2 using DESeqDataSetFromTximport to account for potential differences in effective transcript length across samples.

### Statistical methods

Baseline demographic, anthropometric, and physical performance characteristics were stratified by analytic group (KOA Pain, KOA No Pain, No KOA No Pain). Group differences were evaluated for two associations: KOA Pain versus No KOA No Pain, and KOA No Pain versus No KOA No Pain. Continuous variables were compared using t-tests for non-skewed variables and Wilcoxon rank-sum tests for skewed variables (daily step count). Categorical variables were compared using chi-squared tests, or Fisher’s exact tests when any expected cell count was <5.

Associations between gene expression and KOA group were evaluated using DESeq2 (version 1.46.0, R). A single model was fitted to all participants, with KOA group entered as a three-level factor (No KOA No Pain [reference], KOA Pain, KOA No Pain). The two primary contrasts (KOA Pain vs. No KOA No Pain and KOA No Pain vs. No KOA No Pain) were extracted from this model. All DESeq2 models were adjusted for sex, clinic site, age, race/ethnicity (non-Hispanic White vs. other), VAT mass, ASAT mass, multimorbidity count, daily step count, and time gap between ASAT biopsy and knee radiograph. BMI was not included as a covariate due to multi-collinearity with ASAT and VAT mass variables (variance inflation factor (VIF) of BMI = 6.5 [acceptable VIF <5]). DESeq2 fits a negative binomial generalized linear model to estimate differential gene expression and uses Wald tests to assess the significance of regression coefficients. Participants with knee radiograph, ASAT RNA sequencing data and complete covariate data were included in the model fitting (n=117). Prior to modeling, genes were excluded if fewer than five participants had ≥10 counts. Only genes annotated as “protein coding” in the Ensembl v94 database were included. Multiple testing was addressed using the Benjamini-Hochberg false discovery rate (FDR) procedure within each contrast, with statistical significance defined as FDR <0.05. For the analyses, a positive log2 fold change indicates higher gene expression in the respective KOA group relative to the No KOA No Pain group.

Gene set enrichment analyses (GSEA) were performed using the fgsea package in R to identify biological pathways and gene sets associated with each of the two primary contrasts[27]. Genes were ranked according to the DESeq2 Wald test statistic, with higher values indicating greater expression in the respective KOA group relative to the No KOA No Pain group. Enrichment analyses were performed using Hallmark gene set pathways. Gene sets were mapped from gene symbols to Ensembl gene identifiers using the Ensembl v94 annotation. For each gene set, the normalized enrichment score (NES), nominal P value, and Benjamini-Hochberg adjusted P value were calculated. Gene sets with an FDR <0.05 were considered significantly enriched. The direction of enrichment was determined by the sign of the NES, with positive values indicating enrichment among genes with higher expression in the KOA group.

As a secondary analysis, sex-by-KOA group interaction terms were added to the DESeq2 models to evaluate whether associations between gene expression and KOA group differed by sex. For each primary contrast, the sex-by-group interaction was tested using a Wald test of the corresponding interaction coefficient (KOA Pain x women and KOA No Pain x women), which represents the difference in log2 fold change (women minus men) between the KOA group and No KOA No Pain. Genes with a statistically significant sex-by-KOA group interaction (FDR <0.05) were identified for each contrast. Sex-stratified DESeq2 models were subsequently fitted to characterize the direction and magnitude of the group-specific associations in men and women, reporting genes with significant sex-by-group interactions. GSEA was also performed on the sex-by-group interaction results for each primary contrast, using the DESeq2 Wald statistics for the corresponding interaction terms to rank genes and applying the same gene set collections and enrichment procedures described above. To aid interpretation of the direction and magnitude of sex-specific pathway associations, GSEA was also performed separately in men and women using the full ranked gene lists from the sex-stratified DESeq2 models. Results from these sex-stratified analyses are reported only for gene sets with a significant sex-by-group interaction in the interaction GSEA (FDR <0.05)

To evaluate whether estimated adipose tissue cell-type composition differed across analytic groups, cell-type proportions derived from RNA sequencing data using a previously described deconvolution approach[28]. Briefly, a deconvolution pipeline for ASAT was optimized by benchmarking publicly available algorithms using a signature matrix derived from ASAT single-nuclei RNAseq data, then applied to publicly available ASAT pseudobulk RNAseq data[28]. This pipeline was then applied to our ASAT bulk RNAseq dataset (n=117) to estimate cell-type proportions in ASAT in all 3 groups. Cell-type proportions for each group were compared using linear regression models, fitted separately for each cell type. The same two primary contrasts were examined. Models were fitted, controlling for the same covariates used in the DESeq2 models.

Heteroskedasticity-consistent (HC3) standard errors were used for all models. Model-adjusted mean proportions for each group were estimated as marginal means using emmeans (version 2.0.3, R). The two prespecified contrasts were tested using Wald tests on the difference in adjusted means from the same model.

## RESULTS

### Participant characteristics

The analytic sample included 117 SOMMA participants (51% women) that obtained an ASAT biopsy with bulk RNA sequencing from the biopsy, knee radiographs, and complete data on prespecified covariates (Figure 1). Participants were sorted into 3 groups (Table 1): KOA Pain (n = 31), KOA No Pain (n = 38), and No KOA No Pain (n = 48). The mean age of study participants was 75.8 ± 4.1 years and did not differ significantly across KOA groups. Compared to those in No KOA No Pain, BMI and waist circumference were significantly higher in the KOA No Pain group (p < 0.01 for both). ASAT and VAT mass were significantly higher in the KOA No Pain group (p < 0.05). ASAT and VAT mass were also higher in those in the KOA Pain group, but did not reach significance (Table 1). Compared to those in No KOA No Pain, walking speed and stair climb were significantly lower in both KOA groups, and daily step count was significantly lower in KOA No Pain (p < 0.05; Table 1).

**Figure 1.**
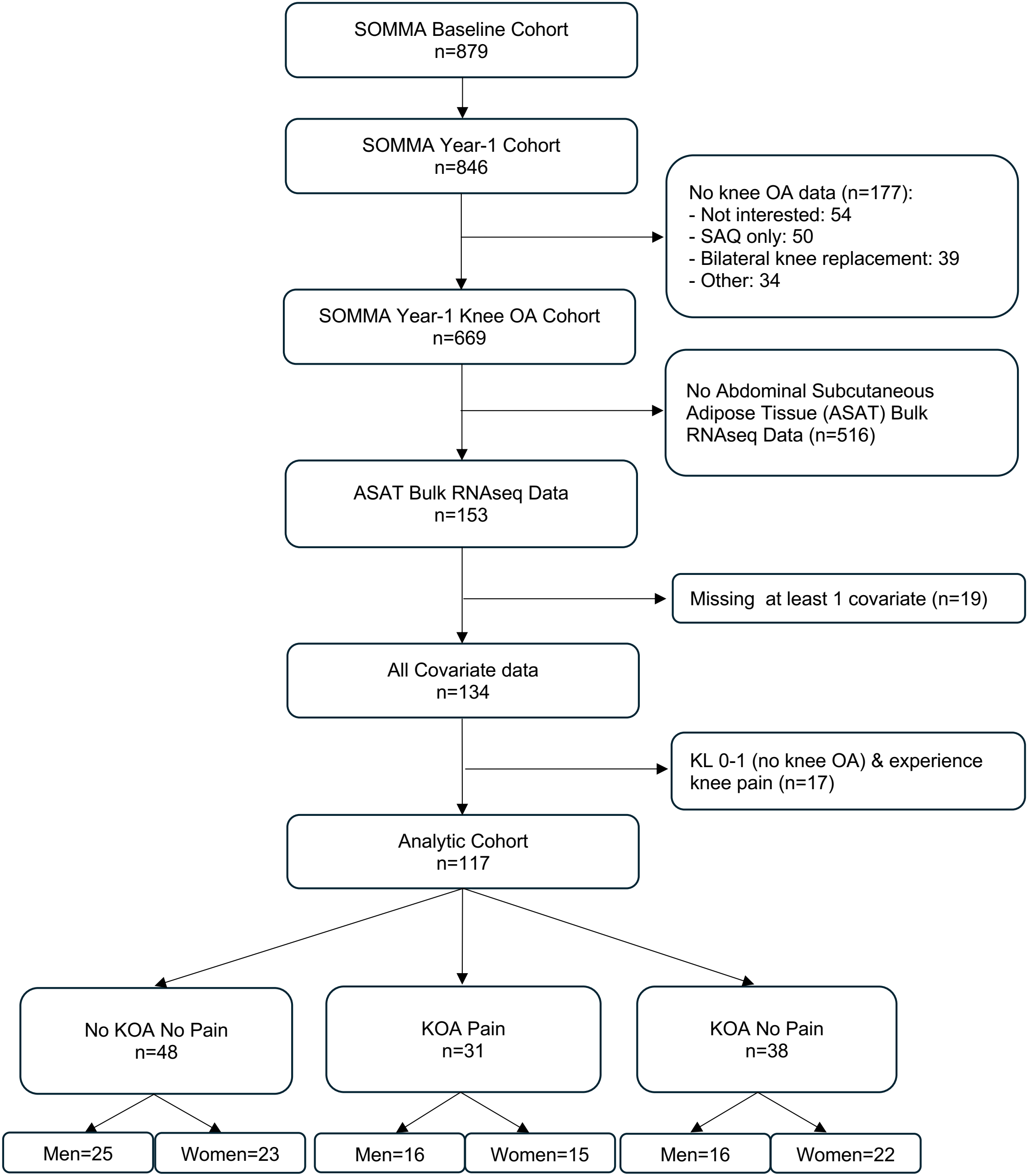
Analytic cohort consort diagram.

**Table 1.** Study participant characteristics.

| **Variable** | **No KOA No Pain<br>N=48** | **KOA Pain<br>N=31** | **KOA No Pain<br>N=38** |
|---|---|---|---|
| Age, years | 75.7 ± 4.0 | 74.8 ± 4.0 | 76.6 ± 4.3 |
| Women | 23 (47.9) | 15 (48.4) | 22 (57.9) |
| Site, Pittsburgh | 24 (50.0) | 11 (35.5) | 20 (52.6) |
| Non-Hispanic White | 43 (89.6) | 29 (93.5) | 36 (94.7) |
| BMI, kg/m<sup>2</sup> | 26.6 ± 4.3 | 27.2 ± 3.0 | 29.6 ± 4.4** |
| Waist circumference | 90.7 ± 14.6 | 94.4 ± 10.1 | 102.1 ± 11.6*** |
| ASAT mass, kg | 6.0 ± 2.5 | 6.7 ± 2.5 | 8.2 ± 3.1*** |
| VAT mass, kg | 3.7 ± 1.7 | 3.6 ± 1.6 | 4.5 ± 1.9* |
| Walking speed for 400m walk, m/s | 1.14 ± 0.16 | 1.05 ± 0.20* | 1.01 ± 0.14*** |
| Stair climb, stairs/sec | 1.74 ± 0.29 | 1.48 ± 0.49* | 1.53 ± 0.35** |
| Daily step count, steps/day* | 5567 (3850, 7539) | 6133 (4311, 8855) | 3860 (2598, 5531)* |
| SOMMA Multimorbidity index | 0.63 ± 0.94 | 0.81 ± 0.79 | 1.03 ± 1.20 |
| Knee Pain, experienced at least monthly with mild or greater severity in knee with greater OA score, n (%) | 0 (0.0) | 31 (100.0) | 0 (0.0) |

Continuous variables are presented as mean ± SD, or as median (IQR) for skewed variables (marked with \*). Categorical variables are summarized as n (%). Asterisks for "KOA Pain" and "KOA No Pain" are based on comparisons between the respective KOA group and the No KOA No Pain group. P-values for continuous variables were calculated using a two-sample t-test for non-skewed data and a Wilcoxon rank-sum test for skewed data. When the equal-variance assumption was not met for non-skewed data, the t-test p-value was calculated using the Satterthwaite method. P-values for categorical variables were calculated using a chi-square test or Fisher’s exact test when one or more expected counts were less than 5.
\* = p-value < 0.05, \*\* = p-value < 0.01, \*\*\* =p-value < 0.001

### ASAT demonstrates divergent transcriptomic signatures across KOA groups

Compared to the No KOA No Pain group, 20 differentially expressed genes (DEGs [FDR <0.05]) were observed in ASAT from the KOA Pain group, including *KCNB1*, *NRG4*, *PRDM6*, and *EPHA4* (Table 2). No significant DEGs were observed in KOA No Pain compared to No KOA No Pain. Despite this, GSEA identified coordinated pathway-level differences in both contrasts (Figure 2; Supplemental Tables S1-S2). Eleven gene sets were found significantly enriched in both KOA groups, of which 6 showed enrichment in the same direction and 5 in opposite directions. In the KOA Pain group, Hallmark gene sets for complement, inflammatory response, TNFα signaling via NF-κB, interferon alpha and gamma response, and KRAS signaling (up) were positively enriched, indicating higher expression than in No KOA No Pain. In the KOA No Pain group, complement, inflammatory response, and TNFα signaling via NF-κB, and KRAS signaling (up) were negatively enriched, indicating lower expression than in No KOA No Pain. Adipogenesis, oxidative phosphorylation, and fatty acid metabolism pathways were found positively enriched in both KOA groups. Supplemental Figure S1 summarizes the pairwise overlap coefficients in gene membership among Hallmark gene sets significantly enriched (FDR < 0.05) in the KOA groups, indicating the extent to which the enriched pathways are redundant with one another. Overlap was generally low (median 0.020, IQR [0.005-0.046]), indicating that the enriched gene sets shared relatively few genes and were not largely redundant in their gene membership.

**Figure 2.**
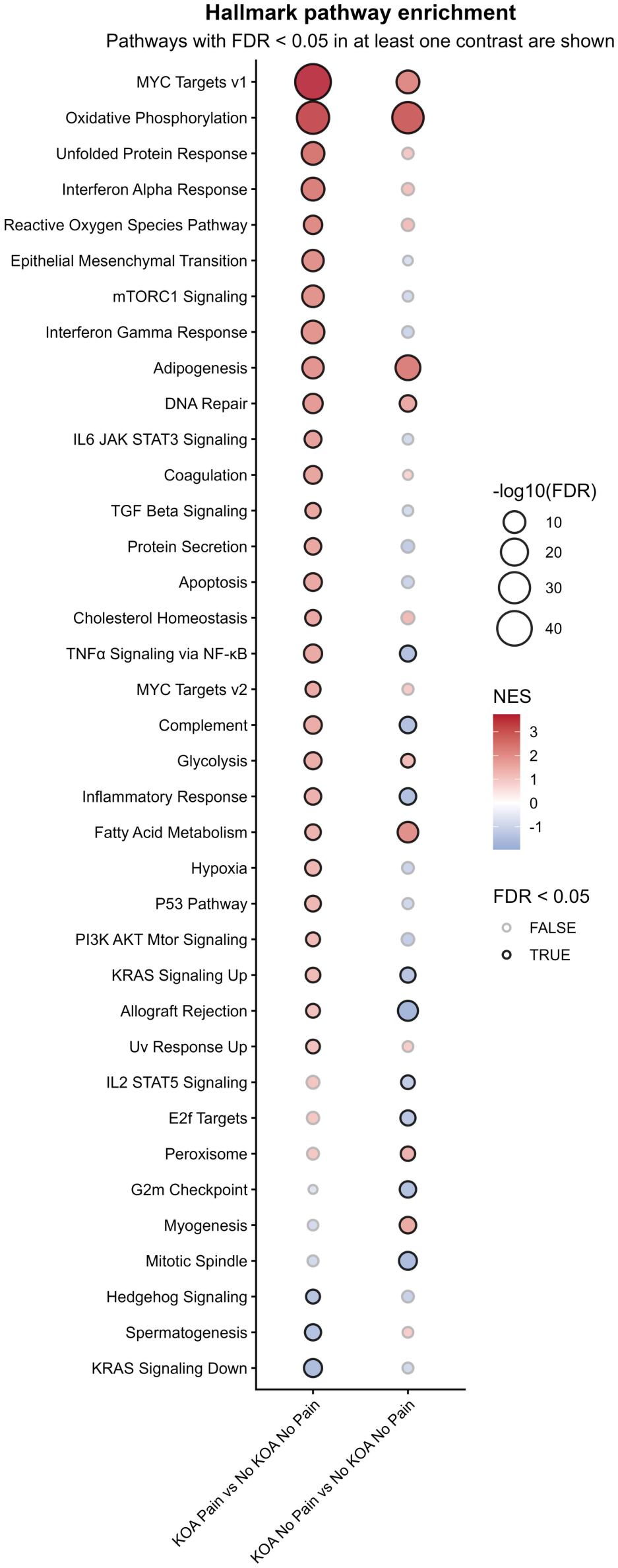
Pathway enrichment of genes differentially expressed in KOA groups relative to the No KOA No Pain group. Bubble plots showing the Hallmark gene sets enriched in each of the 2 KOA groups vs No KOA No Pain association analyses. The KOA Pain group comparison is shown in the left column, and the KOA No Pain group comparison is shown in the right column. Bubble size represents -log10(FDR) for the KOA analyses, bubble fill represents normalized enrichment score (NES), and the bubble outline indicates whether the pathway was significant (FDR < 0.05) in either KOA analysis.

**Table 2.** Significant ASAT gene expression associations across KOA pain states.

| **GENEID** | **SYMBOL** | **baseMean** | **KOA Pain vs.<br>No KOA No Pain** | **KOA No Pain vs.<br>No KOA No Pain** |
|  |  |  | **Log2 Fold Change ± SE** |  |
|---|---|---|---|---|
| ENSG00000176165 | FOXG1 | 28.4 | -3.39 ± 0.67** | -0.77 ± 0.65 |
| ENSG00000198650 | TAT | 17.3 | -1.18 ± 0.25* | -0.18 ± 0.24 |
| ENSG00000158445 | KCNB1 | 1354.6 | -0.80 ± 0.17* | -0.35 ± 0.17 |
| ENSG00000116106 | EPHA4 | 231.6 | -0.52 ± 0.12* | -0.09 ± 0.11 |
| ENSG00000243130 | PSG11 | 11.4 | -1.38 ± 0.31* | -0.48 ± 0.30 |
| ENSG00000169752 | NRG4 | 24.4 | -1.77 ± 0.40* | -0.68 ± 0.38 |
| ENSG00000091138 | SLC26A3 | 5.6 | -2.66 ± 0.60* | -0.15 ± 0.56 |
| ENSG00000124507 | PACSIN1 | 22.1 | -0.90 ± 0.21* | -0.10 ± 0.20 |
| ENSG00000061455 | PRDM6 | 35.8 | -1.21 ± 0.27* | -0.05 ± 0.27 |
| ENSG00000134207 | SYT6 | 5.7 | -2.27 ± 0.52* | -0.71 ± 0.48 |
| ENSG00000133466 | C1QTNF6 | 205.6 | -0.44 ± 0.10* | -0.03 ± 0.10 |
| ENSG00000184402 | SS18L1 | 217.5 | -0.41 ± 0.10* | -0.25 ± 0.10 |
| ENSG00000269437 | NXF2B | 3.3 | -2.67 ± 0.64* | -0.79 ± 0.61 |
| ENSG00000185621 | LMLN | 184.7 | -0.46 ± 0.11* | -0.27 ± 0.11 |
| ENSG00000015520 | NPC1L1 | 47.0 | -0.78 ± 0.19* | -0.17 ± 0.18 |
| ENSG00000228486 | C2orf92 | 115.4 | -0.50 ± 0.12* | -0.16 ± 0.12 |
| ENSG00000161647 | MPP3 | 143.1 | -0.49 ± 0.12* | -0.22 ± 0.12 |
| ENSG00000153093 | ACOXL | 25.9 | -1.04 +/- 0.26* | -0.06 +/- 0.25 |
| ENSG00000073734 | ABCB11 | 110.2 | -1.05 +/- 0.26* | -0.44 +/- 0.25 |
| ENSG00000144134 | RABL2A | 210.6 | -0.28 +/- 0.07* | -0.07 +/- 0.07 |

Differential expression was estimated using DESeq2, comparing participants in each KOA group to the No KOA No Pain group. Models were adjusted for sex, clinic site, age, race/ethnicity, VAT mass, ASAT mass, multimorbidity count, daily step count, and time gap between biopsy and Xray. A positive log2 fold change indicates greater gene expression in participants in the respective KOA group compared to No KOA No Pain. All genes with FDR < 0.05 in at least one contrast are shown.
\* = FDR < 0.05; \*\* = FDR < 0.01

### Sex modulates ASAT inflammatory pathway enrichment in the KOA Pain group

In secondary analyses testing sex-by-KOA group interactions, 10 DEGs showed significant sex differences in their associations with the KOA Pain group (Table 3), and none were observed with KOA No Pain. Sex-stratified models were used to characterize the direction and magnitude of significant associations in women and men in the KOA Pain group. The most significant sex difference was observed for *STUM* (women log_2_FC = 1.80 ± 0.47; men log_2_FC = -1.37 ± 0.48; adj p_int_ = 0.0003), a mechanotransduction gene that senses mechanical stimuli in proprioceptive neurons[29]. *TRIB3*, which encodes a protein kinase that regulates the NF-κB inflammatory pathway[30], was also found upregulated in women (log2FC = 1.42 ± 0.38) and downregulated in men (log_2_FC = -0.40 ± 0.20; adj p_int_ = 0.043) (Table 3). *PPP1R3B*, which encodes a protein crucial for liver metabolism and innate immune activation[31], were both found upregulated in men and downregulated in women (adj p_int_ = 0.045) (Table 3).

**Table 3.** ASAT genes with significant sex-by-KOA interactions in the KOA Pain group, with sex-stratified differential expression in women and men.

| **GENEID** | **SYMBOL** | **Women** |  | **Men** |  | **Sex Interaction** | **Hallmark Pathways (Occurrences in any of the 50 Hallmark pathways listed)** |
|  |  | **baseMean** | **log2FC** | **baseMean** | **log2FC** | **Adjusted p-value** |  |
|---|---|---|---|---|---|---|---|
| ENSG00000203685 | STUM | 133.17 | 1.80 ± 0.47 | 192.76 | -1.37 ± 0.48 | 0.00031 |  |
| ENSG00000141579 | ZNF750 | 11.14 | 0.66 ± 0.42 | 11.08 | -2.40 ± 0.40 | 0.00088 |  |
| ENSG00000130487 | KLHDC7B | 29.3 | 2.85 ± 0.59 | 11.9 | -0.31 ± 0.42 | 0.013 |  |
| ENSG00000262660 | AC139530.2 | 2.04 | 0.76 ± 2.90 | 3.29 | -3.08 ± 1.87 | 0.013 |  |
| ENSG00000274646 | RPS9 | 344.25 | 0.71 ± 0.61 | 269.31 | -2.95 ± 0.78 | 0.024 | Allograft Rejection |
| ENSG00000133794 | ARNTL | 219.03 | -0.61 ± 0.21 | 223.25 | 0.52 ± 0.17 | 0.026 |  |
| ENSG00000274226 | TBC1D3H | 3.45 | 4.91 ± 3.13 | 1.85 | -7.63 ± 4.23 | 0.026 |  |
| ENSG00000277974 | TBC1D3H | 3.45 | 4.91 ± 3.13 | 1.85 | -7.63 ± 4.23 | 0.026 |  |
| ENSG00000101255 | TRIB3 | 142.97 | 1.42 ± 0.38 | 81.48 | -0.40 ± 0.20 | 0.043 | Cholesterol Homeostasis, P53 Pathway, PI3K AKT Mtor Signaling, mTORC1 Signaling |
| ENSG00000285343 | PPP1R3B | 31.25 | -1.29 ± 3.69 | 24.14 | 45.54 ± 4.23 | 0.045 |  |

Differential expression was estimated using DESeq2 to test the sex-by-“KOA Pain” group interaction, adjusting for age, clinic site, race/ethnicity, VAT mass, ASAT mass, multimorbidity count, daily step count, and time gap between biopsy and knee radiograph. This table includes genes with a false discovery rate (FDR) <0.05 for the sex interaction term, along with the base mean and log2Fold Change (log<sub>2</sub>FC) ± SE from sex-stratified models in women and men.

GSEA of the sex-by-KOA Pain group interaction results identified TNFα signaling via NF-κB and inflammatory response as pathways with significant sex differences in enrichment, with positive enrichment in women and negative enrichment in men (Figure 3A). Though interferon alpha response and interferon gamma response pathways were positively enriched in both women and men in sex-stratified GSEA, interaction analysis revealed that the interferon pathways were significantly stronger in men (Figure 3A, Supplemental Table S3). GSEA of the sex-by-KOA No Pain group interaction results identified positive enrichment of MYC targets v1, oxidative phosphorylation, and adipogenesis to be significantly stronger in men than women (Figure 3B, Supplemental Table S4).

**Figure 3.**
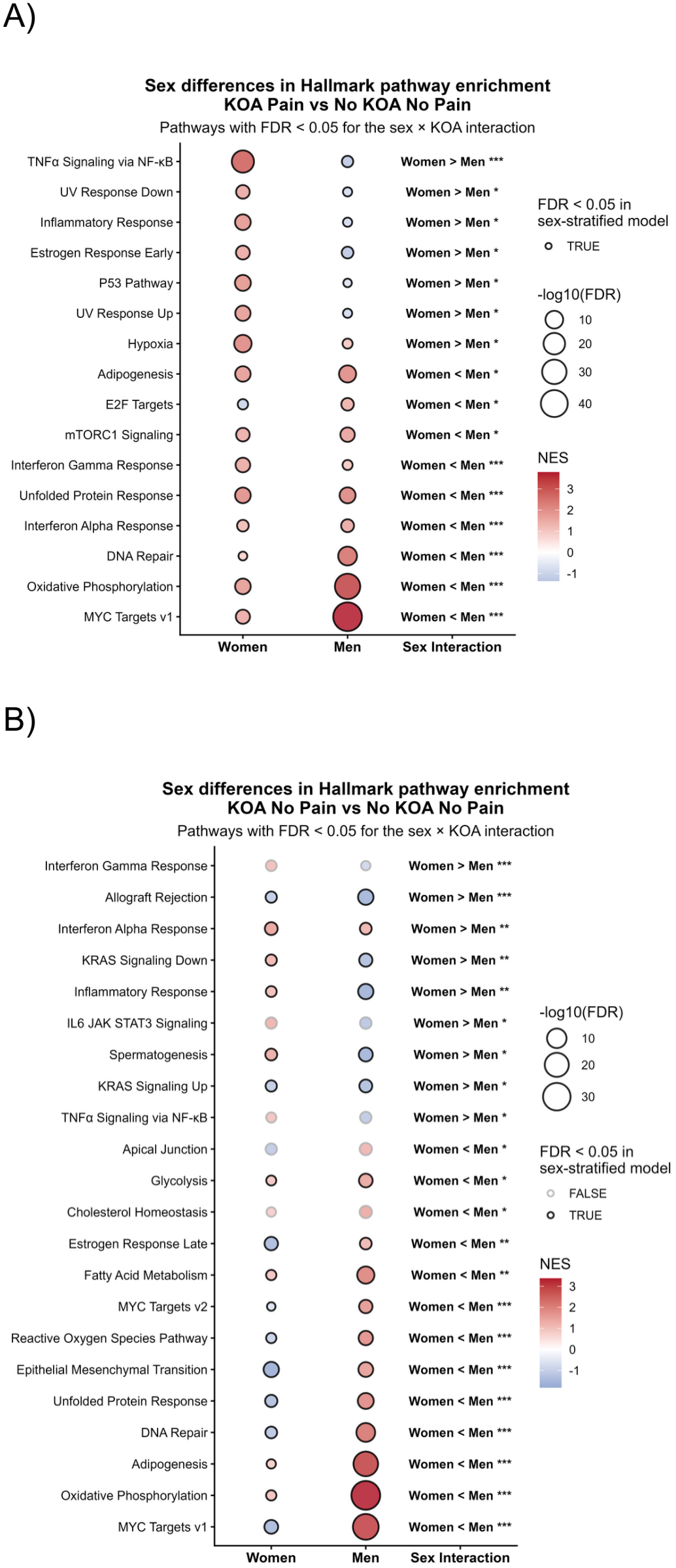
Gene set enrichment analysis of significant sex-by-KOA group interaction with accompanying sex-stratified KOA group analysis. Bubble plots showing the Hallmark gene sets with significant sex differences in enrichment for KOA Pain (A) and KOA No Pain (B), based on sex-by-KOA interaction GSEA analyses (FDR < 0.05). Bubble size represents -log10(FDR) from the sex-stratified GSEA, and bubble fill represents the normalized enrichment score (NES). Bubble outline indicates whether the pathway was significantly enriched (FDR < 0.05) in either sex-stratified analysis. Asterisks denote statistical significance in the sex-interaction analyses: * = FDR < 0.05; ** = FDR < 0.01; *** = FDR < 0.001.

### ASAT deconvolution analysis reveals elevated mast cells in the KOA Pain group

Eight cell types were identified in ASAT biopsies from all patients and included adipocytes, endothelial, macrophage, mast cell, pericyte, preadipocyte, stem cell, and T cell populations. After adjusting for covariates, mast cell type proportion was significantly elevated in ASAT from those in the KOA Pain group compared to the No KOA No Pain group (p < 0.05) (Table 4). A pattern of higher macrophage and lower endothelial cell populations was observed in the KOA Pain group, though neither reached significance (Table 4). No other cell type proportions were found significantly different across KOA groups.

**Table 4.** ASAT cell type proportions across KOA groups relative to the No KOA No Pain group.

| **Cell Type** | **No KOA No Pain** | **KOA Pain** | **KOA No Pain** |
|---|---|---|---|
| Adip | 48.49 (47.31, 49.66) | 48.95 (47.84, 50.07), p=0.57 | 49.10 (48.09, 50.11), p=0.46 |
| Endothelial | 9.01 (8.59, 9.44) | 8.47 (7.93, 9.01), p=0.11 | 8.84 (8.38, 9.30), p=0.6 |
| Macrophage | 8.03 (7.70, 8.36) | 8.50 (7.88, 9.13), p=0.18 | 7.63 (7.18, 8.07), p=0.16 |
| Mastcell | 2.40 (2.25, 2.56) | 2.67 (2.49, 2.85)*, p=0.029 | 2.55 (2.36, 2.74), p=0.26 |
| Pericyte | 4.12 (3.97, 4.28) | 4.02 (3.84, 4.19), p=0.38 | 4.15 (3.99, 4.31), p=0.8 |
| PreAd | 11.94 (11.31, 12.56) | 11.21 (10.81, 11.62), p=0.074 | 11.78 (11.26, 12.30), p=0.72 |
| Stem | 9.04 (8.61, 9.48) | 9.67 (9.16, 10.19), p=0.079 | 9.26 (8.71, 9.81), p=0.56 |
| Tcell | 4.89 (4.57, 5.21) | 4.61 (4.36, 4.86), p=0.2 | 4.64 (4.36, 4.92), p=0.3 |

The values represent the adjusted cell type percentage (95% CI) in each group, adjusted for sex, clinic site, age, race/ethnicity (non-Hispanic White vs. other), VAT mass, ASAT mass, multimorbidity count, daily step count, and time gap between ASAT biopsy and radiograph. P-values test whether each KOA group is significantly different than the No KOA No Pain group. Adip=Adipocyte; PreAd=Preadipocyte; Stem=Stem cell.
\*= p-value < 0.05.

## DISCUSSION

In older adults with radiographic KOA, ASAT gene expression showed divergent immune pathway activation by pain status: ASAT from individuals with painful KOA exhibited amplification of inflammatory cascades, whereas ASAT from individuals with painless KOA displayed a suppressive signature. Sex strongly modified the ASAT transcriptomic response in the KOA Pain group, with greater inflammatory pathway enrichment in women and sex-divergent expression of inflammatory and mechanosensing mediators. Cell type analysis revealed a significantly higher proportion of mast cells in ASAT from individuals with painful KOA. Together, these findings identify distinct ASAT transcriptomic and cellular signatures associated with pain in KOA, providing insight into systemic contributions of distal joint pain and inflammation.

ASAT from participants with painful KOA revealed enrichment of key pathways related to immune regulation and inflammation. Interferon alpha response and interferon gamma response pathways were significantly enriched in the KOA Pain group. Type-I interferons bind receptors directly on dorsal root ganglion (DRG) neurons, which promote mechanical pain sensitivity[32]. Although the link between ASAT interferon responses and knee pain remains unestablished, their enrichment in painful KOA warrants further investigation. Complement signaling, a key component of immune health, was also positively enriched. Complement proteins can promote nociception through DRG neuronal receptors and immune cell recruitment[33] and have been implicated in adipose—cartilage tissue crosstalk in KOA, partly through leptin-mediated activation of the alternative pathway, driving pain[9, 34]. While the directionality of ASAT—joint crosstalk remains unclear, enrichment of these immune pathways suggests that ASAT may play a role in distal joint inflammation and pain.

Key inflammatory pathways enriched in painful KOA were notably suppressed in ASAT from participants with painless KOA, including complement, inflammatory response, TNFα signaling via NF-κB and upstream KRAS signaling. TNFα signaling via NF-κB is a key driver of tissue inflammatory response, where activation leads to recruitment of immune cells in response to tissue injury to promote healing[35]. Prolonged activation can lead to chronic inflammation, and TNFα signaling via NF-κB has specifically been a focus in disentangling KOA inflammation and pain[36]. The observed negative enrichment of this signaling pathway suggests that the absence of pain in KOA may be tied to suppression of crucial inflammatory signaling in ASAT. KRAS Signaling Up (i.e. upstream) demonstrated opposing enrichment across KOA groups, with negative enrichment in ASAT from those with painless KOA. KRAS functions as a molecular switch integrating extracellular signals from cell-surface receptors (upstream signaling) with downstream signaling cascades that regulate cell growth, proliferation, and responses to cellular stress (downstream signaling)[37, 38]. The observed negative enrichment suggests that the KOA phenotype without knee pain may be characterized not only by suppression of inflammatory signaling but also reduced activation of cellular growth and tissue repair responses associated with KRAS. Together, these findings support that ASAT transcriptional responses to KOA differ with the presence of pain, including differential activation of key inflammatory and cellular response pathways.

When examined across sex, the ASAT inflammatory signature in painful KOA appeared to be stronger in women. ASAT from women with painful KOA exhibited amplified inflammatory and immune pathway enrichment, while a notably suppressed – and, in some cases, opposing – signature was observed in men with painful KOA. Additionally, the finding that ASAT from women with painful KOA exhibited increased gene expression of *STUM* suggests a potential mechanism for elevated pain in women through activation of the mechanical stress and nociception-sensing gene[29]. Sexual dimorphism in KOA-related pain is well established. Women experience greater pain severity than men with similar structural deterioration[39], though the mechanisms underlying this disparity remain unclear. Importantly, the sex differences observed here were independent of adiposity, suggesting that adipose tissue quality and inflammatory activity, rather than quantity, may provide mechanistic insight into sex-specific pain phenotypes. This distinction is especially relevant given the emerging evidence that glucagon-like peptide-1 receptor agonists (GLP-1RA), which lower body mass through reduction in fat and muscle, improve pain and functional outcomes in KOA[40]. This puzzling yet apparent connection between metabolic health, GLP-1RA treatment and improved KOA-related pain further highlights adipose tissue as a regulator of distal joint disease and pain.

Elevated mast cells in ASAT from participants with painful KOA further supports a systemic shift toward immune activation in ASAT associated with distal joint pain. In the synovium, mast cell activity has been observed in KOA with inflammation, chondrocyte apoptosis, and cartilage breakdown through the release of histamine, tryptase, and inflammatory cytokines[41]. Mast cells also reside in close proximity to nerve fibers, where they may contribute to neuroinflammation and pain[42]. Though not significant, we also observed an increased macrophage population in participants with painful KOA. Macrophage polarization is a crucial avenue in understanding KOA pathogenesis and pain[43]. Although the ASAT—joint relationship remains unclear, elevated ASAT mast cells in those with painful KOA parallel synovial findings, suggesting that mast cell-associated responses may extend beyond the affected joint.

This study has several strengths, including a large, well-characterized population of older, ambulatory individuals with ASAT biopsies, state-of-the-art RNAseq analysis, and KOA presence and severity defined by validated structural and pain assessments[16]. However, ASAT biopsies were available for only 153 of 879 total SOMMA participants, resulting in small subsets across the three groups that require validation in a larger cohort. Additionally, 17 participants with knee pain but no radiographic KOA were excluded owing to insufficient power and the study’s focus on KOA-specific pain; ASAT gene expression in non-KOA pain warrants future study. Gene expression was assessed only in ASAT; VAT, IFP, intermuscular adipose, and other fat depots were not examined. Our group’s recent pilot study of single-cell RNAseq in intramuscular fat from women with painful KOA versus those without KOA or pain found upregulation of genes related to adaptive and inflammatory pathways[44], suggesting potential similarities across adipose depots. Futher studies are needed to determine the molecular similarities and differences between ASAT and other fat depots in relation to KOA and pain.

In older adults, inflammatory changes in ASAT gene expression and cell composition differ between painful and painless KOA, and demonstrate varying pain phenotypes and discordance in KOA. To date, ASAT immune regulation has been largely studied in metabolic dysregulation and obesity. With rapidly evolving insight on metabolic contributions to knee pain, it is especially important that we understand how the quality of adipose, not just quantity, contributes to distal joint tissue health and pain.

## Key Takeaways

### What was already known on this topic

Adipose tissue is an active inflammatory organ. Some adipose depots including visceral adipose and local joint (infrapatellar fat pad) adipose have been linked to knee OA outcomes and pain.

### What this study adds

ASAT transcriptomic and cellular features are reflective of knee OA pain states through divergent activation of inflammatory pathways. This highlights ASAT as a key tissue in understanding tissue crosstalk and pain activation in knee OA.

### How this study might affect research, practice or policy

ASAT is an accessible tissue, making it a viable avenue for further research in knee OA and potential target for pain in this disease.

## Funding

The Study of Muscle, Mobility and Aging is supported by funding from the National Institute on Aging, grant number AG059416. Study infrastructure support was funded in part by NIA Claude D. Pepper Older American Independence Centers at University of Pittsburgh (P30AG024827) and Wake Forest University (P30AG021332) and the Clinical and Translational Science Institutes, funded by the National Center for Advancing Translational Science, at Wake Forest University (UL1 0TR001420) and University of Pittsburgh (UL1TR001857). This work was also supported by funding from the SOMMA KOA ancillary study (NIH, grant number AG070647). Adipose tissue collection was supported by SOMMA-AT (NIA grant number AG066474), and adipose tissuse RNAseq analysis was supported by NIH grant DK130640.

## Data Availability

All SOMMA data are publicly available at https://sommaonline.ucsf.edu.

## Notes

### Competing Interest Statement

The authors have declared no competing interest.

## References

1. Allen, K.D., L.M. Thoma, and Y.M. Golightly, Epidemiology of osteoarthritis. Osteoarthritis Cartilage, 2022. 30(2): p. 184–195.

2. Collins, K.H., et al., Osteoarthritis as a systemic disease. Nat Rev Rheumatol, 2026. 22(2): p. 105–117.

3. Wenham, C.Y. and P.G. Conaghan, The role of synovitis in osteoarthritis. Ther Adv Musculoskelet Dis, 2010. 2(6): p. 349–59.

4. Collins, K.H., et al., Adipose tissue is a critical regulator of osteoarthritis. Proc Natl Acad Sci U S A, 2021. 118(1).

5. Coppack, S.W., Pro-inflammatory cytokines and adipose tissue. Proc Nutr Soc, 2001. 60(3): p. 349–56.

6. Welhaven, H.D., et al., Leptin drives osteoarthritis pain through sensory neuron reprogramming independent of cartilage signaling. Osteoarthritis Cartilage, 2026.

7. Liu, Z., et al., Novel perspectives on leptin in osteoarthritis: Focus on aging. Genes Dis, 2024. 11(6): p. 101159.

8. Gløersen, M., et al., Associations of Body Mass Index With Pain and the Mediating Role of Inflammatory Biomarkers in People With Hand Osteoarthritis. Arthritis Rheumatol, 2022. 74(5): p. 810–817.

9. Collins, K.H., et al., Adipose-derived leptin and complement factor D mediate osteoarthritis severity and pain. Science Advances, 2025. 11(17): p. eadt5915.

10. Li, S., et al., Association of Visceral Adiposity With Pain but Not Structural Osteoarthritis. Arthritis Rheumatol, 2020. 72(7): p. 1103–1110.

11. Wang, M.G., P. Seale, and D. Furman, The infrapatellar fat pad in inflammaging, knee joint health, and osteoarthritis. NPJ Aging, 2024. 10(1): p. 34.

12. Wagner, J.G., et al., Relationships Between the Infrapatellar Fat Pad and Patellofemoral Joint Osteoarthritis Differ With Body Mass Index and Sex. J Orthop Res, 2025. 43(4): p. 770–779.

13. Yue, S., et al., The biphasic role of the infrapatellar fat pad in osteoarthritis. Biomed Pharmacother, 2024. 179: p. 117364.

14. Zhou, S., et al., Source and hub of inflammation: The infrapatellar fat pad and its interactions with articular tissues during knee osteoarthritis. Journal of Orthopaedic Research, 2022. 40(7): p. 1492–1504.

15. Ahn, C., et al., Subcutaneous adipose tissue-secreted proteins as endocrine regulators of physical and cognitive function in older adults. Mol Metab, 2025. 99: p. 102213.

16. Cummings, S.R., et al., The Study of Muscle, Mobility and Aging (SOMMA): A Unique Cohort Study About the Cellular Biology of Aging and Age-related Loss of Mobility. J Gerontol A Biol Sci Med Sci, 2023. 78(11): p. 2083–2093.

17. Zamora, Z., et al., Percutaneous biopsies of skeletal muscle and adipose tissue in individuals older than 70: methods and outcomes in the Study of Muscle, Mobility and Aging (SOMMA). Geroscience, 2024. 46(3): p. 3419–3428.

18. Kothari, M., et al., Fixed-flexion radiography of the knee provides reproducible joint space width measurements in osteoarthritis. Eur Radiol, 2004. 14(9): p. 1568–73.

19. Kellgren, J.H. and J.S. Lawrence, Radiological assessment of osteo-arthrosis. Ann Rheum Dis, 1957. 16(4): p. 494–502.

20. Altman, R.D. and G.E. Gold, Atlas of individual radiographic features in osteoarthritis, revised. Osteoarthritis Cartilage, 2007. 15 **Suppl A**: p. A1-56.

21. Altman, R.D., et al., Atlas of individual radiographic features in osteoarthritis. Osteoarthritis Cartilage, 1995. 3 **Suppl A**: p. 3-70.

22. Distefano, G., et al., Skeletal Muscle Composition, Power, and Mitochondrial Energetics in Older Men and Women With Knee Osteoarthritis. Arthritis Rheumatol, 2024. 76(12): p. 1764–1774.

23. Conroy, M.B., et al., Muscle strength, mass, and quality in older men and women with knee osteoarthritis. Arthritis Care Res (Hoboken), 2012. 64(1): p. 15–21.

24. Migueles JH, R.A., Huber F, Sabia S, van Hees VT, GGIR: A Research Community–Driven Open Source R Package for Generating Physical Activity and Sleep Outcomes From Multi-Day Raw Accelerometer Data. Journal for the Measurement of Physical Behaviour, 2019. 2(3): p. 188–196.

25. Mau, T., et al., Muscle Mitochondrial Bioenergetic Capacities Are Associated With Multimorbidity Burden in Older Adults: The Study of Muscle, Mobility and Aging. J Gerontol A Biol Sci Med Sci, 2024. 79(7).

26. Bray, N.L., et al., Near-optimal probabilistic RNA-seq quantification. Nat Biotechnol, 2016. 34(5): p. 525–7.

27. Korotkevich, G., et al., Fast gene set enrichment analysis. bioRxiv, 2016.

28. Ahn, C., et al., Optimized RNA sequencing deconvolution illustrates the impact of obesity and weight loss on cell composition of human adipose tissue. Obesity (Silver Spring), 2025. 33(5): p. 936–948.

29. Desai, B.S., A. Chadha, and B. Cook, The stum gene is essential for mechanical sensing in proprioceptive neurons. Science, 2014. 343(6176): p. 1256-9.

30. Prescott, J.A., J.P. Mitchell, and S.J. Cook, Inhibitory feedback control of NF-κB signalling in health and disease. Biochemical Journal, 2021. 478(13): p. 2619–2664.

31. Creasy, K.T., et al., Ppp1r3b is a metabolic switch that shifts hepatic energy storage from lipid to glycogen. Sci Adv, 2025. 11(20): p. eado3440.

32. Barragán-Iglesias, P., et al., Type I Interferons Act Directly on Nociceptors to Produce Pain Sensitization: Implications for Viral Infection-Induced Pain. The Journal of Neuroscience, 2020. 40(18): p. 3517–3532.

33. Warwick, C.A., et al., The complement cascade in the regulation of neuroinflammation, nociceptive sensitization, and pain. J Biol Chem, 2021. 297(3): p. 101085.

34. Tjandra, P.M., et al., Complement factor D (adipsin) mediates pressure-pain hypersensitivity post destabilization of medial meniscus injury. Arthritis Res Ther, 2025. 27(1): p. 221.

35. Arkoudi, K., et al., An NF-kB/TNF-alpha signalling feedback loop acts to coordinate tissue regeneration and macrophage behaviour in zebrafish. NPJ Regen Med, 2025. 10(1): p. 27.

36. Semenistaja, S., et al., Distinct late-stage osteoarthritis profiles identified through NF-kappaB, TNF-alpha, and TGF-beta-driven synovial inflammation and pain. Sci Rep, 2025. 15(1): p. 30288.

37. Uniyal, P., et al., KRAS Mutations in Cancer: Understanding Signaling Pathways to Immune Regulation and the Potential of Immunotherapy. Cancers (Basel), 2025. 17(5).

38. Klomp, J.A., et al., Defining the KRAS- and ERK-dependent transcriptome in KRAS-mutant cancers. Science, 2024. 384(6700): p. eadk0775.

39. Glass, N., et al., Examining sex differences in knee pain: the Multicenter Osteoarthritis Study. Osteoarthritis Cartilage, 2014. 22(8): p. 1100–1106.

40. Bliddal, H., et al., Once-Weekly Semaglutide in Persons with Obesity and Knee Osteoarthritis. N Engl J Med, 2024. 391(17): p. 1573–1583.

41. Wang, Q., et al., IgE-mediated mast cell activation promotes inflammation and cartilage destruction in osteoarthritis. Elife, 2019. 8.

42. Mai, L., et al., Involvement of Mast Cells in the Pathophysiology of Pain. Frontiers in Cellular Neuroscience, 2021. **Volume 15 -** 2021.

43. Geraghty, T., et al., Acute systemic macrophage depletion in osteoarthritic mice alleviates pain-related behaviors and does not affect joint damage. Arthritis Res Ther, 2024. 26(1): p. 224.

44. Elingaard-Larsen, L.O., et al., Single-Nuclei Resolution of Intermuscular Adipose Tissue Indicates an Inflammation-Associated Cellular Profile in Individuals With Knee Osteoarthritis: Findings From the SOMMA KOA Ancillary Study. Aging Cell, 2026. 25(1): p. e70348.

