## Supplemental File for "Divergent Abdominal Subcutaneous Adipose Tissue Inflammatory Signatures Across Knee Osteoarthritis Pain States: The Study of Muscle, Mobility and Aging (SOMMA)"

#### Table S1. KOA Pain group ASAT gene set enrichment analysis

| Pathway | Set Size | NES | Direction | p-adj |
|---|---|---|---|---|
| MYC Targets V1 | 215 | 3.731 | Up | 1.68E-44 |
| Oxidative Phosphorylation | 212 | 3.425 | Up | 3.84E-34 |
| Interferon Alpha Response | 138 | 2.575 | Up | 1.35E-12 |
| Unfolded Protein Response | 110 | 2.75 | Up | 1.9E-12 |
| Interferon Gamma Response | 272 | 2.153 | Up | 2.56E-12 |
| MTORC1 Signaling | 204 | 2.195 | Up | 1.2E-10 |
| Epithelial Mesenchymal Transition | 197 | 2.236 | Up | 3.15E-10 |
| Adipogenesis | 205 | 2.139 | Up | 3.15E-10 |
| DNA Repair | 160 | 2.024 | Up | 2.12E-07 |
| Reactive Oxygen Species Pathway | 58 | 2.36 | Up | 0.00000303 |
| TNFα signaling via NFκB | 215 | 1.746 | Up | 0.00000628 |
| KRAS Signaling Dn | 184 | -1.785 | Down | 0.00000765 |
| Coagulation | 152 | 1.836 | Up | 0.0000151 |
| Apoptosis | 173 | 1.764 | Up | 0.0000186 |
| Complement | 232 | 1.667 | Up | 0.0000286 |
| Glycolysis | 205 | 1.642 | Up | 0.0000837 |
| IL6 JAK STAT3 Signaling | 93 | 1.904 | Up | 0.000137 |
| Protein Secretion | 97 | 1.773 | Up | 0.000318 |
| Inflammatory Response | 214 | 1.56 | Up | 0.000343 |
| Spermatogenesis | 121 | -1.654 | Down | 0.000617 |
| Hypoxia | 205 | 1.484 | Up | 0.00129 |
| P53 Pathway | 207 | 1.438 | Up | 0.00129 |
| Cholesterol Homeostasis | 76 | 1.759 | Up | 0.0016 |
| Fatty Acid Metabolism | 160 | 1.526 | Up | 0.00168 |
| TGF Beta Signaling | 59 | 1.778 | Up | 0.00278 |
| H MYC Targets V2 | 58 | 1.725 | Up | 0.00469 |
| KRAS Signaling Up | 214 | 1.365 | Up | 0.00924 |
| PI3K AKT MTOR Signaling | 114 | 1.394 | Up | 0.0276 |
| Hedgehog Signaling | 36 | -1.566 | Down | 0.0298 |
| Allograft Rejection | 280 | 1.249 | Up | 0.0333 |
| UV Response Up | 183 | 1.225 | Up | 0.0386 |

Using the results of the differential expression analysis, gene set enrichment analysis (GSEA) was performed to identify pathways that were significantly enriched in individuals in the KOA Pain group across the Hallmark database. Pathway enrichment “Up” indicates positive enrichment (higher overall expression in those in the KOA Pain case group compared to the No KOA No Pain group). Adjusted p-values (p-adj) represent false discovery rate (FDR)–corrected enrichment p-values. Set Size denotes the number of genes in the pathway included in the analysis, and the Normalized Enrichment Score (NES) reflects the direction and magnitude of enrichment. Only those with FDR $< 0.05$ shown.

### Table S2. KOA No Pain group ASAT gene set enrichment analysis

| Pathway | Set Size | NES | Direction | p-adj |
| --- | --- | --- | --- | --- |
| Oxidative Phosphorylation | 212 | 3.165 | Up | 2.02E-31 |
| Adipogenesis | 205 | 2.579 | Up | 4.29E-16 |
| MYC Targets V1 | 215 | 2.382 | Up | 1.51E-12 |
| Fatty Acid Metabolism | 160 | 2.243 | Up | 4.41E-09 |
| Allograft Rejection | 280 | -1.962 | Down | 3.08E-08 |
| Mitotic Spindle | 209 | -1.821 | Down | 0.0000128 |
| Myogenesis | 202 | 1.697 | Up | 0.000296 |
| DNA Repair | 160 | 1.748 | Up | 0.000304 |
| Inflammatory Response | 214 | -1.703 | Down | 0.000304 |
| Complement | 232 | -1.664 | Down | 0.000312 |
| G2M Checkpoint | 197 | -1.675 | Down | 0.000391 |
| TNFα signaling via NFκB | 215 | -1.638 | Down | 0.000747 |
| KRAS Signaling Up | 214 | -1.55 | Down | 0.00371 |
| E2F Targets | 213 | -1.537 | Down | 0.00448 |
| Peroxisome | 105 | 1.54 | Up | 0.0137 |
| IL2 STAT5 Signaling | 214 | -1.377 | Down | 0.04 |
| Glycolosis | 205 | 1.359 | Up | 0.0436 |

Using the results of the differential expression analysis, gene set enrichment analysis (GSEA) was performed to identify pathways that were significantly enriched in individuals in the KOA No Pain group across the Hallmark database. “Up” indicates positive enrichment (higher overall expression in those in the KOA No Pain case group compared to No KOA No Pain). Adjusted p-values (p-adj) represent false discovery rate (FDR)–corrected enrichment p-values. Set Size denotes the number of genes in the pathway included in the analysis, and the Normalized Enrichment Score (NES) reflects the direction and magnitude of enrichment. Only those with FDR $< 0.05$ shown.

### Table S3. Sex-by-KOA Pain group interaction gene set enrichment analysis

| Pathway | Set Size | NES | Direction | p-adj |
|---|---|---|---|---|
| MYC Targets v1 | 228 | -3.055 | Down | 1.05E-29 |
| Oxidative Phosphorylation | 218 | -2.594 | Down | 5.28E-17 |
| TNFα Signaling via NF-κB | 215 | 2.295 | Up | 4.15E-11 |
| DNA Repair | 168 | -2.101 | Down | 1.92E-07 |
| Interferon Alpha Response | 139 | -2.062 | Down | 6.39E-07 |
| Unfolded Protein Response | 114 | -1.819 | Down | 0.000354 |
| Interferon Gamma Response | 274 | -1.568 | Down | 0.000918 |
| E2F Targets | 215 | -1.471 | Down | 0.0126 |
| mTORC1 Signaling | 207 | -1.48 | Down | 0.0126 |
| Inflammatory Response | 214 | 1.488 | Up | 0.0149 |
| UV Response Down | 148 | 1.528 | Up | 0.0156 |
| Estrogen Response Early | 208 | 1.43 | Up | 0.0201 |
| Adipogenesis | 206 | -1.432 | Down | 0.021 |
| P53 Pathway | 212 | 1.419 | Up | 0.0251 |
| Hypoxia | 208 | 1.398 | Up | 0.0251 |
| UV Response Up | 182 | 1.412 | Up | 0.0287 |

Using the results of the differential expression analyses, GSEA was performed separately for women, men, and the sex-by-“KOA Pain” group interaction to identify Hallmark pathways enriched in the KOA-associated gene expression profiles. For the sex-by-KOA interaction analysis, a positive NES (“Up”) indicates that the pathway shows a more positive OA association in women than in men, whereas a negative NES (“Down”) indicates a more positive OA association in men than in women. Adjusted p-values (p-adj) represent false discovery rate (FDR)–corrected enrichment p-values. Set Size denotes the number of genes in the pathway included in the analysis, and the Normalized Enrichment Score (NES) reflects the direction and magnitude of enrichment. Only those with FDR $< 0.05$ shown.

### Table S4. Sex-by-KOA No Pain group interaction gene set enrichment analysis

| Pathway | Set Size | NES | Direction | p-adj |
| --- | --- | --- | --- | --- |
| MYC Targets v1 | 228 | -3.039 | Down | 1.42E-24 |
| Oxidative Phosphorylation | 218 | -2.837 | Down | 4.86E-19 |
| Adipogenesis | 206 | -2.516 | Down | 1.84E-13 |
| DNA Repair | 168 | -2.22 | Down | 3.41E-08 |
| Epithelial Mesenchymal Transition | 200 | -2.079 | Down | 8.96E-08 |
| Unfolded Protein Response | 114 | -2.099 | Down | 0.00000808 |
| Interferon Gamma Response | 274 | 1.802 | Up | 0.00000808 |
| Allograft Rejection | 289 | 1.765 | Up | 0.00000808 |
| Reactive Oxygen Species Pathway | 56 | -2.058 | Down | 0.000295 |
| MYC Targets v2 | 59 | -1.997 | Down | 0.000467 |
| KRAS Signaling Down | 185 | 1.598 | Up | 0.00198 |
| Estrogen Response Late | 210 | -1.549 | Down | 0.0024 |
| Inflammatory Response | 214 | 1.596 | Up | 0.00361 |
| Fatty Acid Metabolism | 162 | -1.564 | Down | 0.00361 |
| Interferon Alpha Response | 139 | 1.632 | Up | 0.0093 |
| Glycolysis | 208 | -1.408 | Down | 0.0132 |
| Apical Junction | 218 | -1.362 | Down | 0.0209 |
| KRAS Signaling Up | 212 | 1.402 | Up | 0.0388 |
| Spermatogenesis | 123 | 1.476 | Up | 0.0466 |
| IL6 JAK STAT3 Signaling | 93 | 1.491 | Up | 0.0471 |
| TNFα Signaling via NF-κB | 215 | 1.374 | Up | 0.0471 |
| Cholesterol Homeostasis | 77 | -1.456 | Down | 0.048 |

Using the results of the differential expression analyses, GSEA was performed separately for women, men, and the sex-by-“KOA No Pain” interaction to identify Hallmark pathways enriched in the KOA-associated gene expression profiles. For the sex-by-KOA interaction analysis, a positive NES (“Up”) indicates that the pathway shows a more positive OA association in women than in men, whereas a negative NES (“Down”) indicates a more positive OA association in men than in women. Adjusted p-values (p-adj) represent false discovery rate (FDR)–corrected enrichment p-values. Set Size denotes the number of genes in the pathway included in the analysis, and the

Normalized Enrichment Score (NES) reflects the direction and magnitude of enrichment. Only those with FDR $< 0.05$ shown.

### Figure S1. Gene membership overlap in significantly enriched Hallmark pathways across KOA group associations

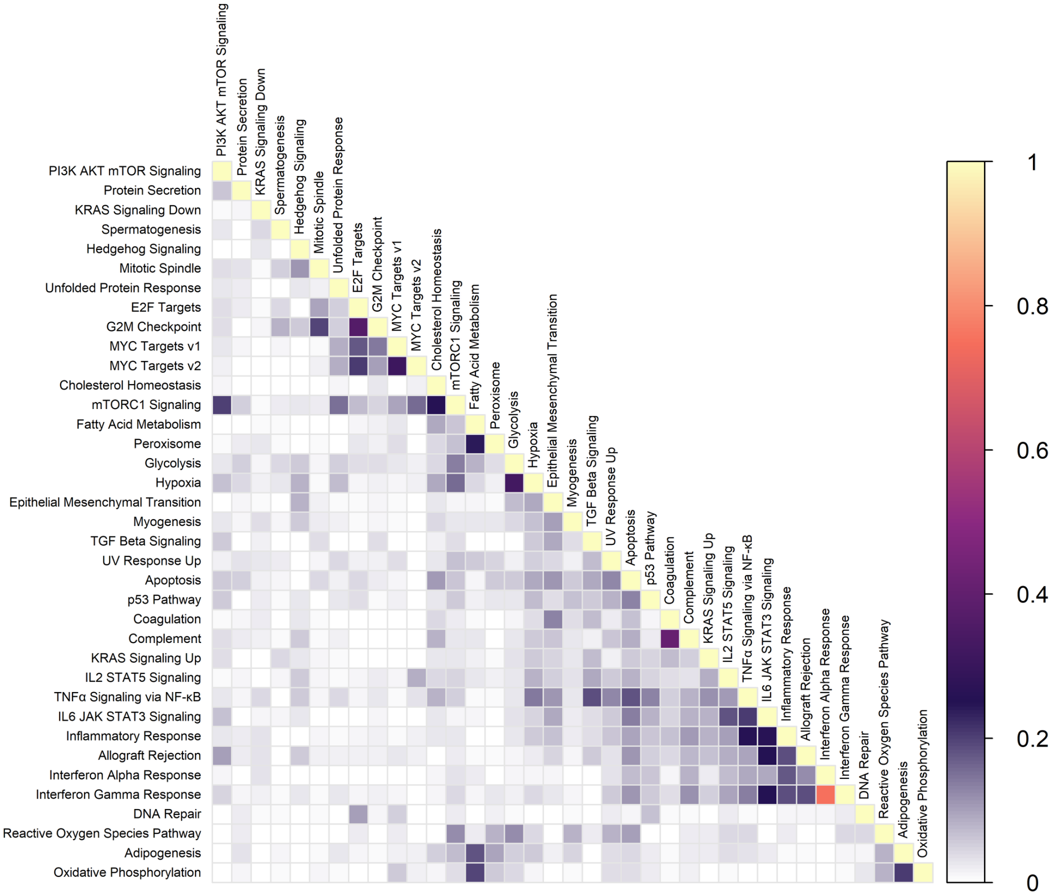



Heatmap of pairwise overlap coefficients ($|A \cap B| / \min(|A|, |B|)$) in gene membership among Hallmark gene sets significantly enriched ($FDR < 0.05$) in at least one contrast. Color indicates the overlap coefficient, from 0 (no shared genes) to 1 (the smaller gene set is entirely contained within the larger). Gene sets are ordered by hierarchical clustering.
